# Deep evolutionary origins of PPAR-associated lipid metabolism and chemical-response pathways

**DOI:** 10.64898/2026.12.18.775157

**Authors:** Shaleen Glasgow, Lisa M. Kamendulis, Barbara A. Hocevar, James E. Klaunig, Stephen Glaholt, Joseph R. Shaw, John K. Colbourne

**Affiliations:** Centre for Environmental Research and Justice, and School of Bioscience, University of Birmingham, UK; School of Public Health, Bloomington, Indiana University, USA; O’Neil School of Public and Environmental Affairs, Indiana University, USA

## Abstract

Peroxisome proliferator-activated receptors (PPARs) regulate lipid homeostasis and mediate responses to several environmental and pharmaceutical chemicals in vertebrates, primarily in the liver. However, the evolutionary origins of the broader PPAR-associated metabolic response remain uncertain. We combined comparative genomics with transcriptomic analysis of the microcrustacean *Daphnia pulex* and the mouse *Mus musculus,* using primary cultured mouse hepatocytes treated with the PPARα agonist pirinixic acid (WY-14,643). Of 99 orthologous groups representing 119 human genes involved in PPARα-mediated lipid metabolism, 86 were inferred to originate at the base of the animal phylogeny, and *Daphnia* retained all but five of these ancestral gene families. WY-14,643 induced a broader transcriptional response in whole *Daphnia* than in the mouse, but both species showed enrichment of fatty-acid and lipid metabolism, peroxisomal, xenobiotic-metabolism, and cellular-stress pathways. Concordance was strongest among gene orthologs directly involved in human peroxisomal lipid and fatty-acid metabolism. These findings suggest that the molecular machinery and functional responses associated with PPAR-regulated lipid metabolism predate vertebrate PPAR diversification and the evolutionary origin of the liver. However, the data do not establish activation of a canonical PPARα:RXR complex in *Daphnia*. Further studies linking these conserved transcriptional responses to tissue-specific and organism-level adverse outcomes are needed to determine whether invertebrates such as *Daphnia* can predict mammalian hepatotoxicity.

## Introduction

Research into human health and safety typically relies on mammalian models. This is particularly true in regulatory toxicology, where rodents constitute the vast majority of subjects in drug and chemical safety testing – especially for assessing systemic adverse effects on organ function. However, considerable ethical concerns about using mammalian models have prompted calls for new approaches (*1, 2*). Additionally, there is a continual need to improve human and environmental health protection by deepening our understanding of the fundamental mechanisms of toxicology. One important area of study is improving our understanding of the evolutionary origins and conservation of the biological pathways involved in responses to toxic substances. By examining whether adverse responses to toxic agents are shared across distantly related species through evolutionary descent, we can apply information from alternative models more reliably to protect other species, including humans (*3*). In this case study, we aimed to explore the functional conservation of a Peroxisome Proliferator-Activated Receptor (PPAR)-mediated pathway and PPAR-associated toxicity pathways, given their core roles in metabolic regulation in the vertebrate liver and the uncertain evolutionary origin and functional conservation of these pathways. We ask: can invertebrate models predict hepatotoxicity without possessing a liver?

PPARs are ligand-activated transcription factors within the nuclear hormone receptor family. They are well known for their ubiquitous role in regulating metabolism and homeostasis in mammals (*4*). The PPARs consist of three isotypes encoded by separate genes. *(i)* PPAR alpha(α) is primarily expressed in hepatocytes and is a key mediator of liver homeostasis through lipid and fatty acid (FA) metabolic processes, including mitochondrial and peroxisomal beta(β)-oxidation of hepatic lipids (*4–6*). PPARα also regulates lipid transport, ketosis, cholesterol, and bile acid metabolism (*4–7*). Although PPARα is activated by endogenous fatty acids, it also binds synthetic ligands, leading to toxicity from pesticides, plasticisers, and industrial and domestic products (*8, 9*). *(ii)* PPAR gamma(γ) is highly expressed in adipocytes and is also found in macrophages, liver, kidney and bone marrow, among other tissues. PPARγ is best known for its role in adipocyte differentiation, lipid storage and the regulation of glucose homeostasis (*6*). By contrast *(iii)*, PPAR beta(β)/delta(δ) is expressed largely ubiquitously, including in skeletal muscle, brown fat and intestine, where it regulates fatty acid oxidation and glucose homeostasis. PPARs are also studied for their roles in pro- and anti-inflammation, as well as in immunity (*10*). To function, the PPARs form heterodimers with the retinoid X receptor α (RXRα) (*5*). After recruiting transcriptional co-regulators, the PPAR:RXR heterodimer binds to the peroxisome proliferator response element (PPRE) in target genes of the signalling pathway, thereby controlling their expression.

The human signalling pathway for the regulation of lipid metabolism (RLM) by PPARα comprises dozens of core regulators, coactivators, and target gene products, as curated by Reactome (R-HSA-400206) (*11*). Although the mechanism is conserved between humans and mice, target gene expression profiles differ (*12*). Consequently, synthetic ligand activation in rodents often leads to hepatomegaly and liver cancer, whereas humans are highly resistant (*13*). Environmental contaminants or pharmaceutical agonists can also hyperactivate these nuclear receptors in non-mammalian vertebrates (e.g., amphibians and fish), leading to hepatic steatosis, metabolic dysfunction, and localised liver necrosis in these taxa (*14, 15*). The presence of this pathway in more distantly related species remains uncertain, given sporadic reports of PPAR homologs and PPAR:RXR heterodimers in invertebrates.

For instance, PPAR homologues and a PPAR:RXR heterodimer that respond to environmental lipids and endocrine disruptors have been identified and characterised in molluscs and echinoderms (*16–18*). However, canonical PPARs have not been described as entirely absent from standard ecdysozoan model invertebrates (*19*). In *Drosophila* (a model insect in genetics), the nuclear receptors E75 and possibly E78, known for regulating the moult cycle, are the closest sequence-based matches to vertebrate PPARs (*19*), although neither forms a heterodimer with RXR or its *Drosophila* orthologue, Ultraspiracle/USP (*20*). Similar to mammalian PPARs, the *Drosophila* Eip75B isoform maintains lipid storage and metabolic flexibility by activating downstream targets such as fatty acid-binding proteins and by regulating peroxisomes (*21, 22*). Like mammalian PPARs, Eip75B also possesses a ligand-binding domain that can be activated by PPARγ agonists (*23*). Yet *Drosophila* also has an orthologue of the human HNF4 gene, which performs many of the core functions of vertebrate PPARα (*24*). Furthermore, two studies analysing crab transcriptomes (Crustacea) in response to a high-fat diet (*25, 26*) suggest that “PPAR signalling” regulates lipid metabolism in the crab hepatopancreas, though possibly not via a PPAR:RXR heterodimer. So far, a comprehensive study on the evolutionary origins and conservation of this molecular signalling network across vertebrates and invertebrates is lacking.

This study compares the transcriptomes of the model crustacean species *Daphnia pulex* and mouse hepatocytes exposed to the PPARα agonist pirinixic acid (WY-14,643). By interpreting these comparative results in light of a phylogenetic analysis of genes involved in the RLM-PPAR pathway across several key taxonomic clades, we conclude that the RLM pathway originated early in metazoan evolutionary history and is functionally conserved between mammalian vertebrates and invertebrates. *Daphnia* may well predict hepatotoxicity in mice and other vertebrates via this pathway; however, functionally equivalent yet evolutionarily distinct or ultra-divergent nuclear hormone receptors may mediate its regulation, resulting in variable patterns of individual gene expression across species.

## Results

### Differential gene expression in response to PPARα agonist treatment

Our comparative toxicology investigation begins by analysing microarray data from whole *Daphnia* and mouse hepatocytes following exposure to the PPARα agonist pirinixic acid. The differential gene expression results are presented as volcano plots (**Figure 1; Supplementary Table 1 A, B**), which reveal a substantially larger transcriptional response in *Daphnia*.

**Figure 1.**
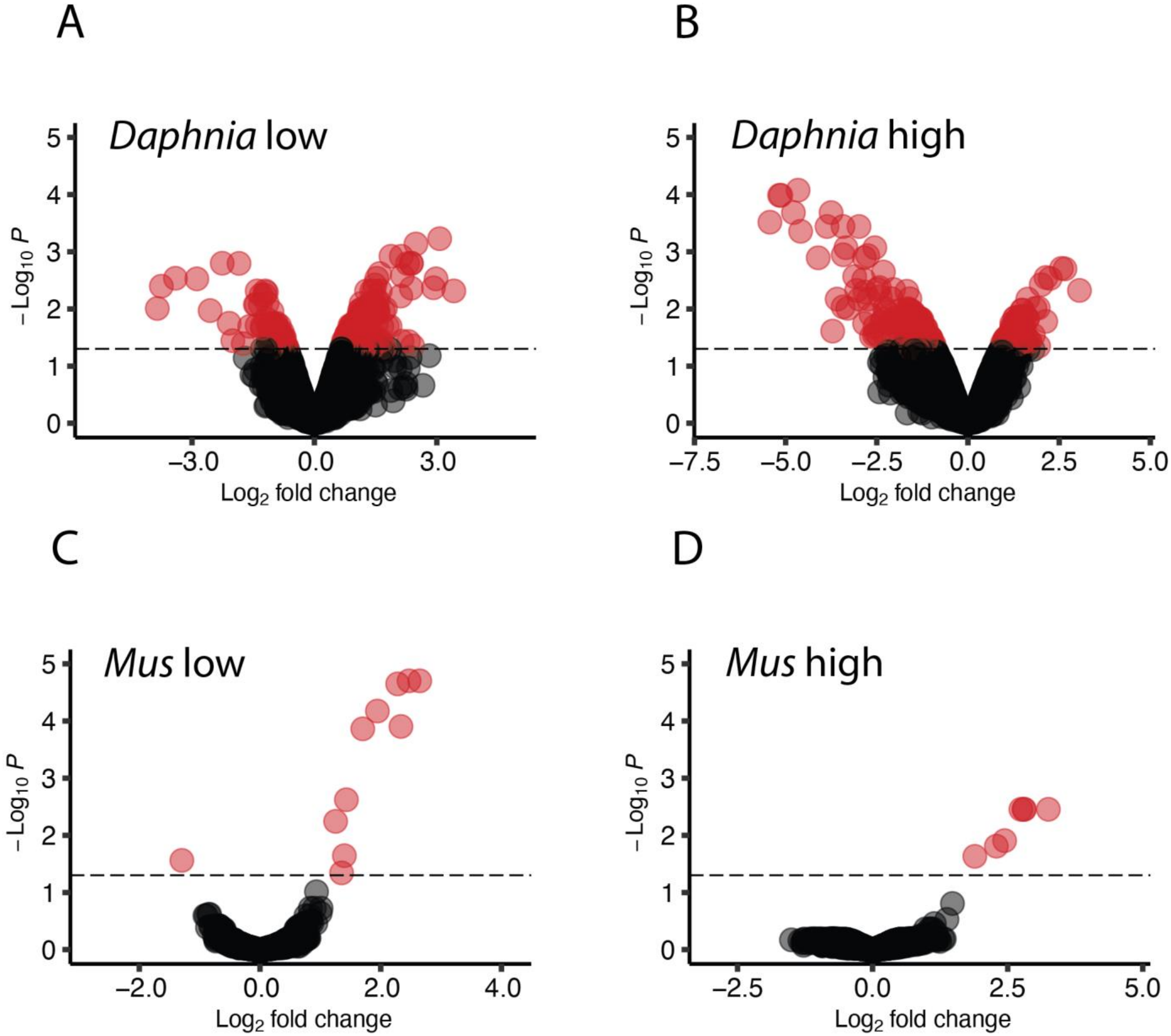
Volcano plots. These depict gene expression levels (Log2 Fold change) and significance (-log10 p < 0.05, FDR-corrected) for *Daphnia* (**A, B**) and primary mouse hepatocytes (**C, D**) exposed to 100 μM (low; **A, C**) and 300 μM (high; **B, D**) doses of pirinixic acid.

When *Daphnia* were exposed to a low dose (LD) of WY-14,643 (Treatment *vs* Control), 89 genes were significantly down-regulated, and 130 were significantly up-regulated (FDR q < 0.05). Similarly, exposure to a high dose (HD) of WY-14,643 revealed 162 down-regulated and 99 up-regulated *Daphnia* genes (FDR q<0.05). Comparing the effects of high and low doses on *Daphnia* gene expression shows a larger overall magnitude of transcriptional change at the higher dose: HD up-regulated (average ± standard error) 0.236 ± 0.002; HD down-regulated -0.297 ± 0.003; LD up-regulated 0.179 ± 0.002; LD down-regulated -0.176 ± 0.002. There are also 82% more significantly down-regulated genes in *Daphnia* exposed to HD than in LD. In contrast, 24% more genes are up-regulated in *Daphnia* exposed to LD than in those exposed to HD. Overall, this experiment uncovered 414 *Daphnia*-responsive genes to WY-14,643 exposure, of which 155 (37.4%) have human and mouse orthologs.

Mouse hepatocytes exposed to low-dose (LD) and high-dose (HD) WY-14,643 revealed only seven significantly up-regulated genes shared between both treatments, along with an additional four up-regulated genes and one significantly down-regulated gene at the low dose (FDR q<0.05). Mouse hepatocytes exposed to HD WY-14,643 exhibit a greater overall magnitude of expression change than those exposed to LD WY-14,643 (HD up-regulated 0.248 ± 0.002; HD down-regulated -0.223 ± 0.002; LD up-regulated 0.160 ± 0.001; LD down-regulated -0.142 ± 0.001). Mouse hepatocytes exposed to LD have 36% more significantly up-regulated differentially expressed genes than those exposed to HD.

The dosage of WY-14,643 administered to mouse hepatocytes and whole *Daphnia* is not equally effective, which may partially explain the order-of-magnitude difference in the number of responsive genes. Furthermore, the whole-organism response observed in *Daphnia* better represents the systemic effect of WY-14,643 across a potentially greater diversity of cell and tissue types than a single mouse cell type. Nevertheless, the differential expression results between these species follow similar patterns: high doses cause greater transcriptional change in both species, and HD and LD show comparable magnitudes of differential expression between species. Additionally, both species show more differentially expressed genes when exposed to LD WY-14,643, particularly in their up-regulated genes.

### Comparative functional enrichment analysis

Next, we tested whether genes responding to HD WY-14,643 treatment possess shared functions in *Daphnia* and mouse hepatocytes using statistical enrichment analysis for GO biological processes (**Figure 2**; **Supplementary Table 2 A, B).** We also mapped *Daphnia* and mouse genes to their single-copy human orthologs using OrthoDB and completed additional statistical enrichment analyses for GObp and Reactome Pathways (**Figure 3 A, B**; **Supplementary Tables 3 A – 4 B**). We used the human orthologs to assess similarity between *Daphnia* and mouse hepatocytes by referencing the functions of genes annotated in human pathways, thereby demonstrating the potential human relevance of the findings. These multiple comparative gene set analyses reveal a high degree of functional conservation in the responsive transcriptomes of the two species.

**Figure 2.**
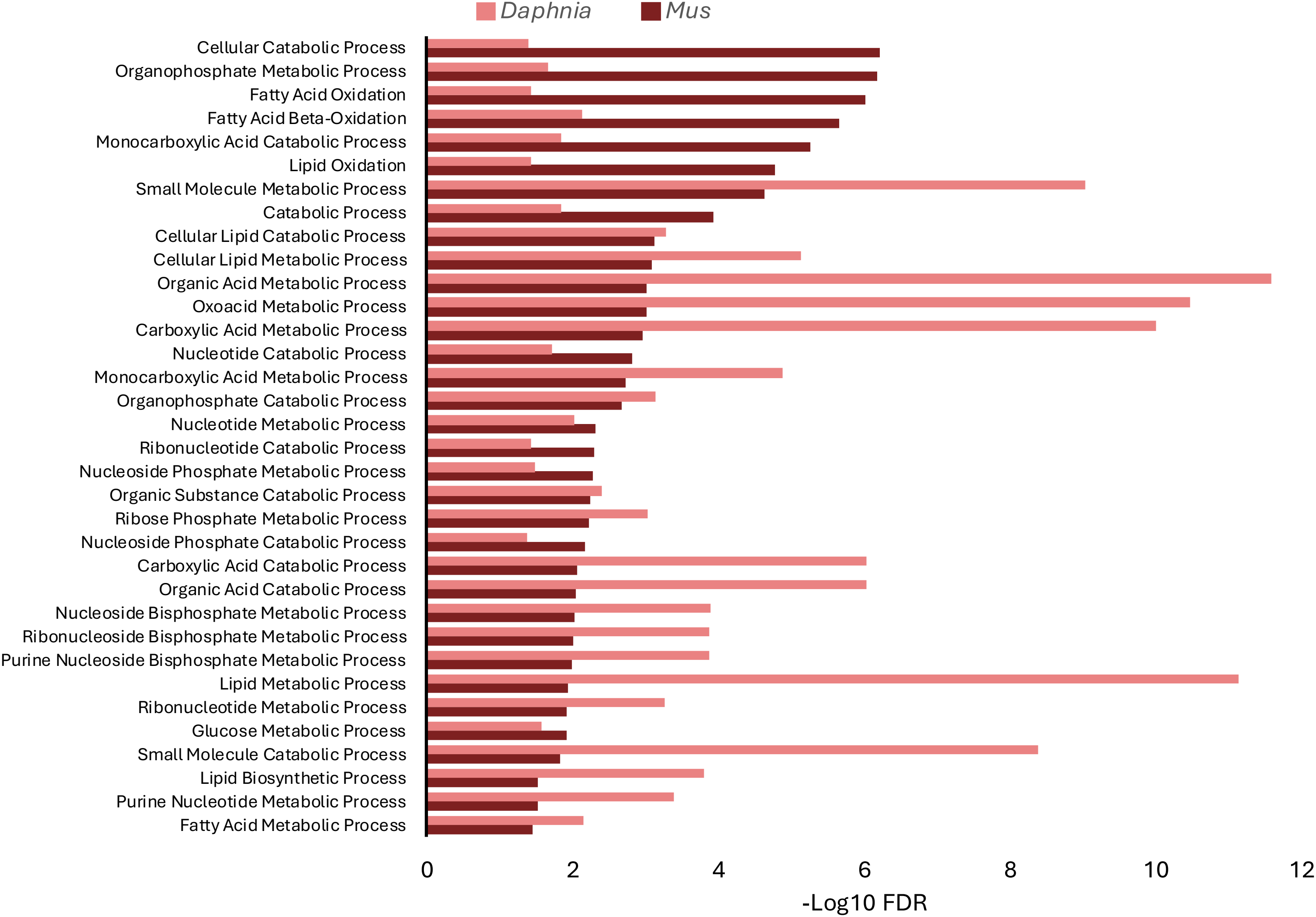
Comparative PANTHER statistical enrichment. The figure shows significantly enriched GO biological processes (-log10 p < 0.05, FDR-corrected) from the analysis of genes that were significantly differentially expressed in *Daphnia* and in primary mouse hepatocytes treated with a high dose of pirinixic acid.

**Figure 3.**
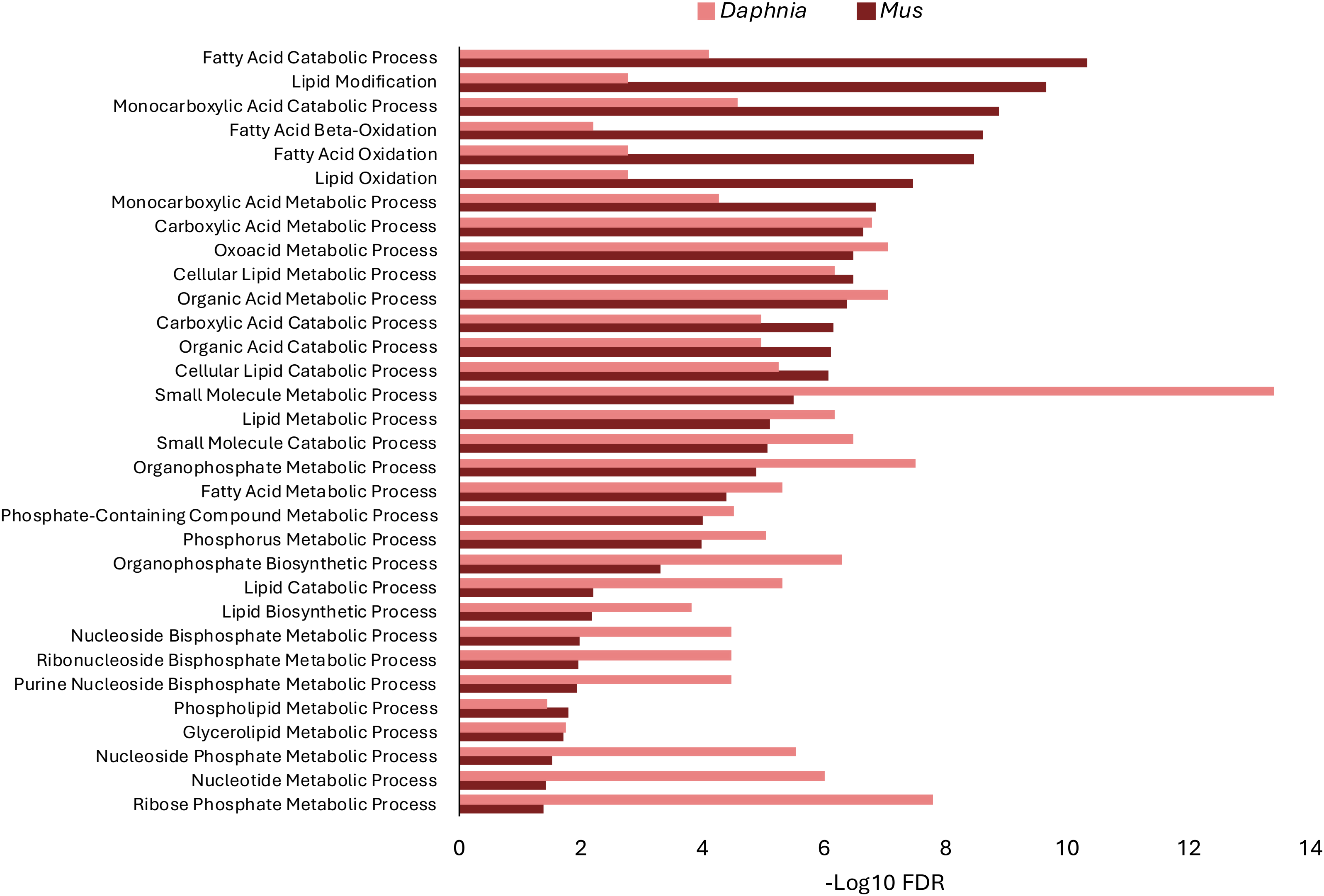
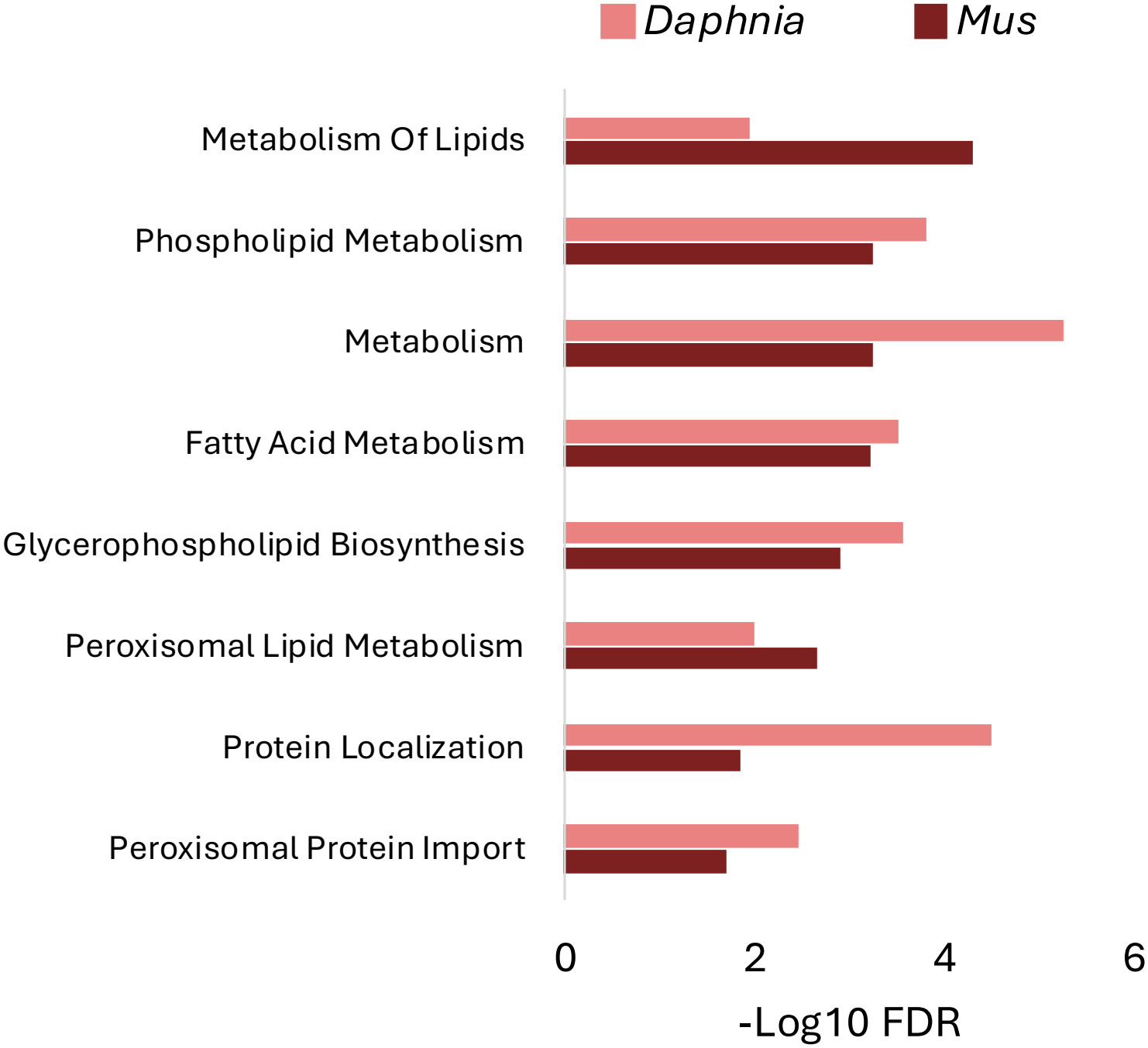
Comparative PANTHER statistical enrichment of orthologous human gene sets. Human orthologs of the significantly differentially expressed genes in *Daphnia* and primary mouse hepatocytes treated with a high dose of pirinixic acid are significantly enriched (FDR-corrected p < 0.05), as determined by comparative PANTHER statistical enrichment analysis. The analysis used human gene identifiers for one-to-one orthologs with *Daphnia* and mouse genes only. **(A)** Significantly enriched GO pathways. **(B)** Significantly enriched Reactome pathways.

When treated with HD WY-14,643, the statistical enrichment analysis indicates that fatty acid and lipid metabolic pathways are significantly up-regulated (FDR < 0.05) in both species (**Figures 2**–**3**). Organophosphate and organic acid (monocarboxylic and carboxylic, i.e., fatty acids) metabolic and catabolic processes are also significantly up-regulated (FDR < 0.05) in the whole-transcriptome GO analysis of *Daphnia* and mouse hepatocytes. Also at HD, human one-on-one Reactome enrichment analysis using PANTHER suggests eight shared, functionally linked pathways through peroxisomes (**Figure 3**), which require imported proteins (via peroxisomal protein import) to properly maintain and execute specialised cellular lipid and fatty acid metabolism. Other processes related to viral infection pathways are downregulated in both species (**Supplemental Table 4 A, B**).

*Daphnia* and mouse hepatocytes treated with LD WY-14,643 show less similarity. However, GO statistical enrichment shows that the catabolic process and organic substance catabolic process are significantly enriched in both species (**Supplemental Table 5 A, B**). A significant upregulation (p<0.05 corrected for FDR) of fatty acid and lipid metabolic pathways is observed in mouse hepatocytes exposed to low concentrations of WY-14,643 (**Supplemental Table 5 B**). We also mapped *Daphnia* and mouse genes to their human orthologs when exposed to a low dose of WY-14,643. We found no GO terms or Reactome Pathways that were significantly enriched in both species (**Supplemental Tables 6 A – 7 B**)

Gene Set Enrichment Analysis (GSEA) shows that, when treated with HD WY-14,643, *Daphnia* and mouse hepatocytes share 7 significantly enriched, up-regulated Hallmark-curated pathways (**Figure 4 A**). These shared pathways, identified by Hallmark gene sets, exhibit coherent expression within two well-defined functional categories: *(i)* metabolism and *(ii)* hormone/cellular stress signalling (*14*). The top five significantly enriched and up-regulated Hallmark pathways in both species are fatty acid metabolism, peroxisome, xenobiotic metabolism, adipogenesis and bile acid metabolism. Fat cell development is closely linked to peroxisomal lipid synthesis and is tightly regulated by steroid hormones, including androgens, as well as core transcription factors. We find the Hallmark gene set “MYC targets V1” significantly downregulated in both models (**Figure 4 A**). LD exposure shows significant enrichment of bile acid metabolism in both species – a pathway associated with PPAR downstream activities. At low dose, MYC targets V1 is downregulated in both species. The gene sets associated with PPAR downstream functions and known toxicity responses are well represented in both high- and low-dose exposure experiments.

**Figure 4.**
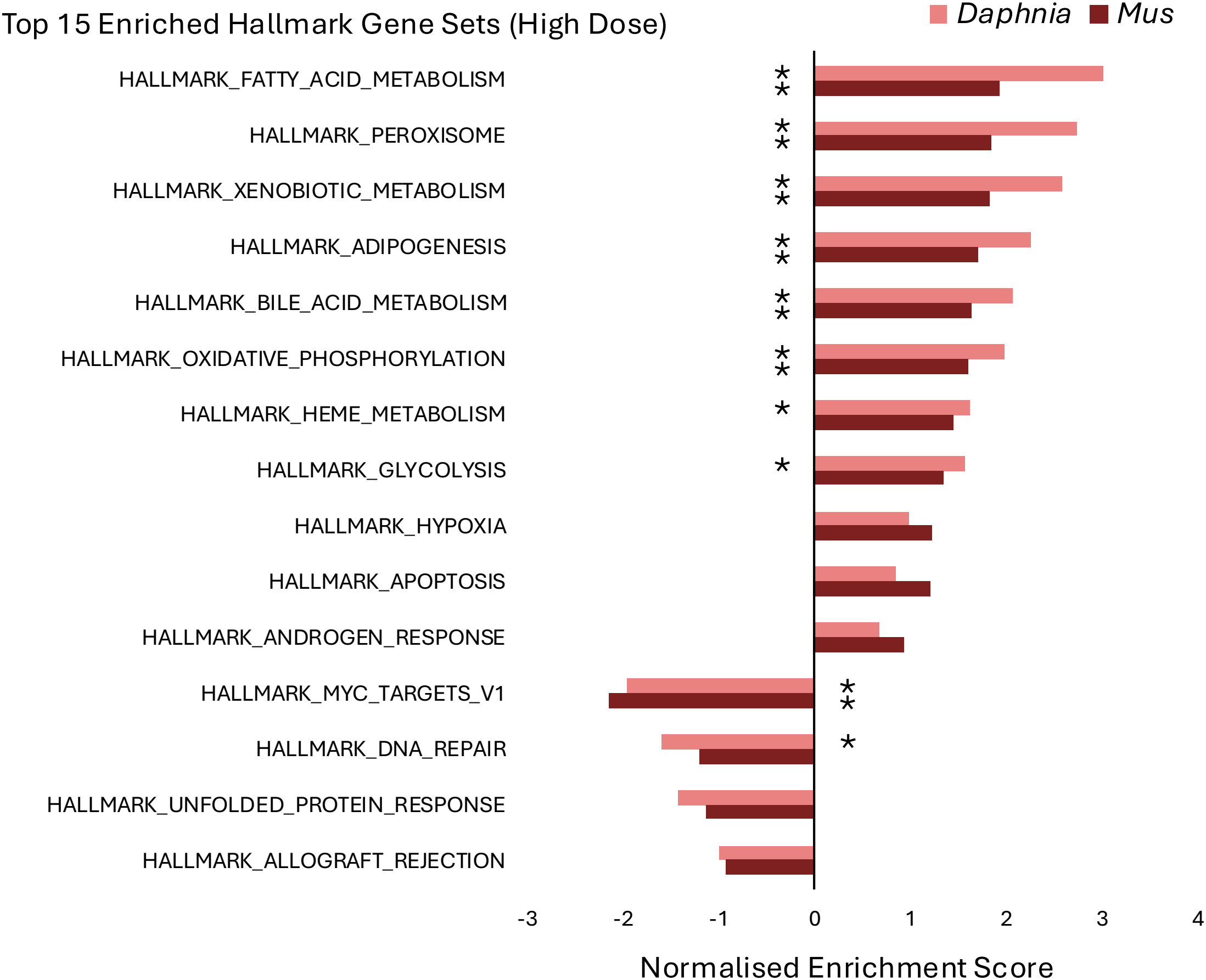
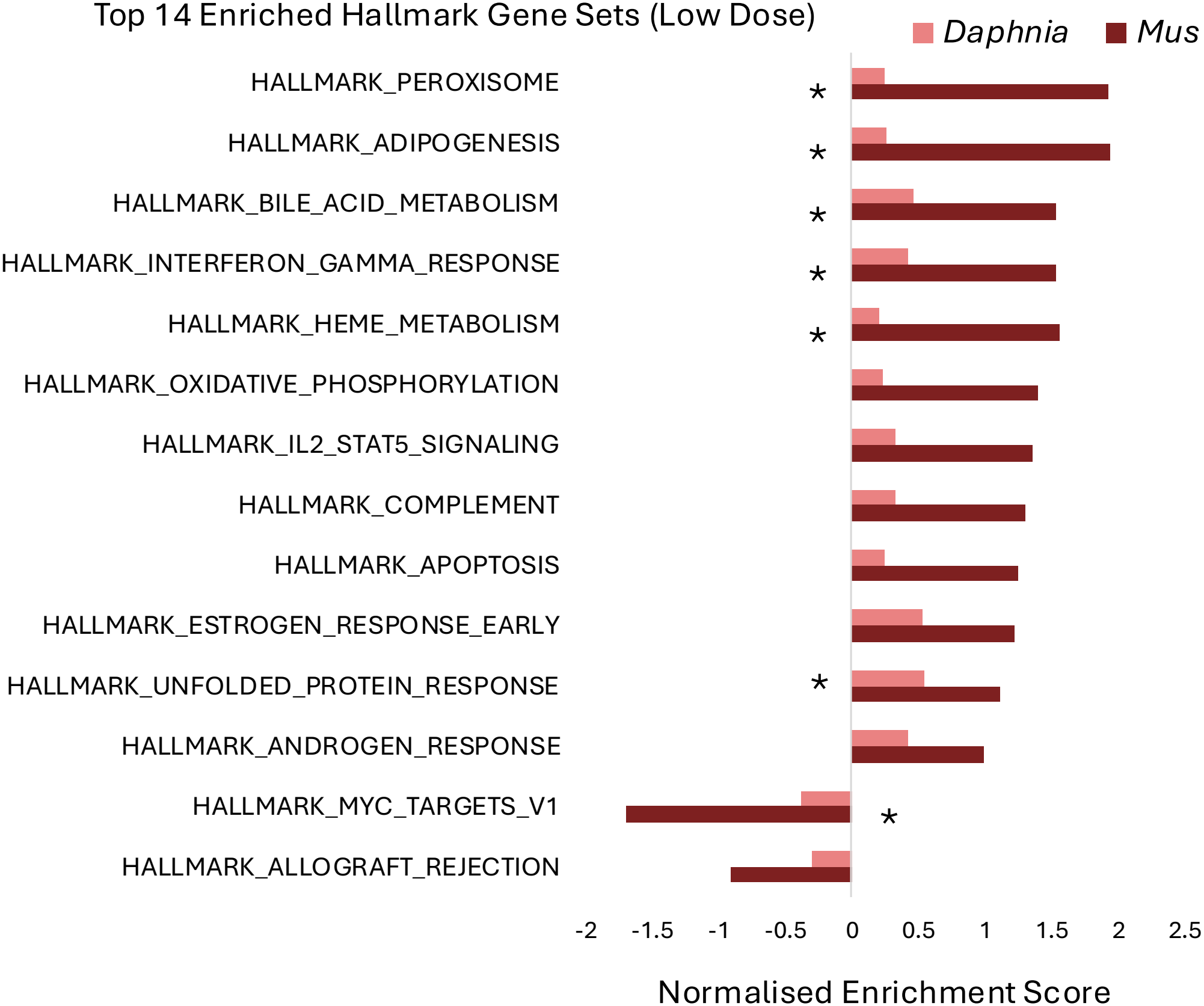
Top enriched gene sets from Gene Set Enrichment Analysis (GSEA). *Daphnia* and mouse hepatocytes were exposed to pirinixic acid at **(A)** high (15 sets) and **(B)** low (14 sets) doses. Normalised enrichment scores were calculated against 50 human Hallmark gene sets (Collection H) in Msigdb. Stars (*) indicate significant enrichment at FDR < 0.05.

### PPAR pathway functional conservation analysis

We next sought an evolutionary perspective to assess how much *Daphnia* share genes with mice and humans that specifically function in the RLM-PPARα pathway. We categorised the 119 protein-coding genes that regulate lipid metabolism via PPAR in humans (R-HSA-400206) into 99 orthologous groups (gene families that share common ancestry throughout speciation; (*27*) based on the animal phylogeny of 13 representative species using OrthoDB.v12 (**Supplemental Table 8)**. A phylogenetic reconstruction of the evolutionary origins of the human PPAR pathway gene families indicates that 86 originate at the root of the animal phylogeny (**Figure 5**); another 11 gene families originate in the common ancestor of vertebrates, while two additional gene families are specific to mammals, and one gene family is specific to humans. Several gene family losses are observed along the arthropod lineage, including one gene family lost across all arthropods and four additional losses in crustaceans. *Daphnia pulex* retains all but five ancestral gene families, and *D. magna* retains all but eight. Some losses observed at the terminal branches may reflect minor differences in genome annotation quality across species. Yet none are as pronounced as the loss of 26 ancestral gene families along the lineage leading to *C. elegans*. Overall, assuming that gene families are unlikely to have originated independently more than once (Dollo Parsimony; (*28*)), the ancestral genome of all animal species possessed most of the genes that participate in the human PPAR-mediated lipid metabolism pathway.

**Figure 5.**
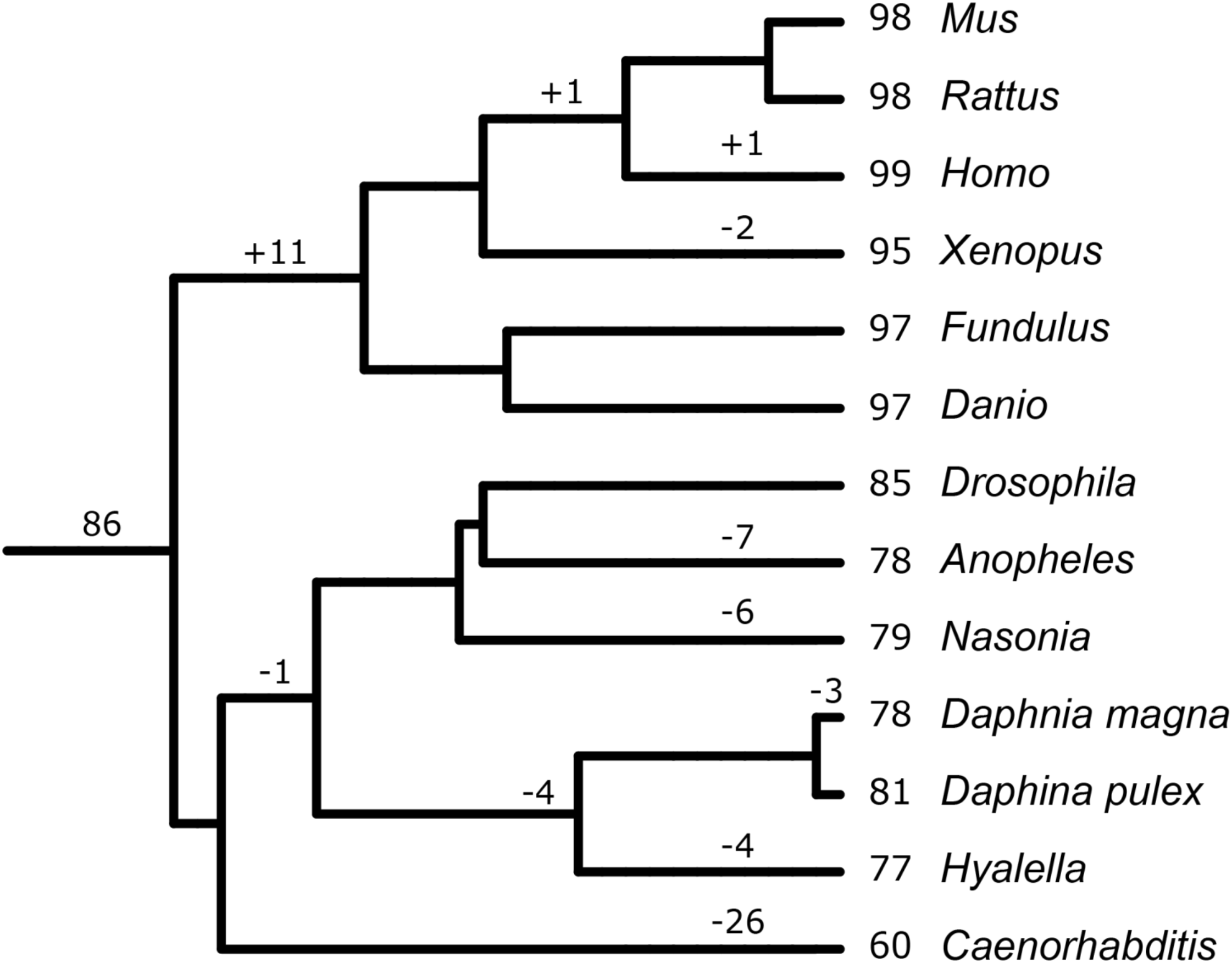
Reconstruction of the evolutionary origins of the human PPAR pathway gene families using Dollo parsimony. Gene families are inferred by OrthoDB V12 and mapped onto a skeletal animal phylogenetic tree representing mammals (*Homo*, *Mus*), tetrapods (mammals plus *Xenopus*), fish (*Danio*, *Fundulus*), vertebrates (*tetrapod* plus fish), insects (*Drosophila*, *Anopheles*, *Nasonia*), crustacea (*Daphnia*, *Hyalella*), arthropods (insects plus crustacea) and Ecdysozoa (arthropods plus *Caenorhabditis*). Gene counts are transformed into binary (presence/absence) profiles, and the number of gene family gains (+) and losses (-) is mapped onto each branch of the tree. 119 human protein genes belong to 99 orthologous gene families. 86 of these gene families originate at the ancestral node of the phylogeny, of which 81 are retained in *Daphnia pulex*.

These ancestral gene families include the vertebrate PPAR lineage, which underwent triplication to form the PPARα, PPARγ, and PPARδ/β genes in the ancestral vertebrate genome. An evolutionary reconstruction of the PPAR gene family with bootstrap support confirms earlier findings (*29*): PPARs form a subfamily of the nuclear receptor superfamily most closely related to the vertebrate NR1D (Rev-Erb) clade and E75 (NR1D3), first identified in *Drosophila* (**Figure 6**). This related subfamily of transcription factors in vertebrates primarily regulates genes involved in metabolic functions, including lipid metabolism, by governing circadian rhythmicity (*30*). Although the gene phylogeny among invertebrates is less well resolved, the lineage consists of single-copy orthologs in all the arthropods, including the *Drosophila* gene Ecdysone-induced protein 75B (CG8127 or Eip75B). This phylogeny therefore suggests that the closest sequence-based matches to vertebrate PPARs in arthropod genomes share ancestry with a vertebrate gene lineage that later diverged by gene duplication into distinct NR1D and PPAR gene families. Stated differently, these invertebrates possess a gene that is an ortholog to both types of vertebrate nuclear receptors and may thus retain ancestral functions performed by both.

**Figure 6.**
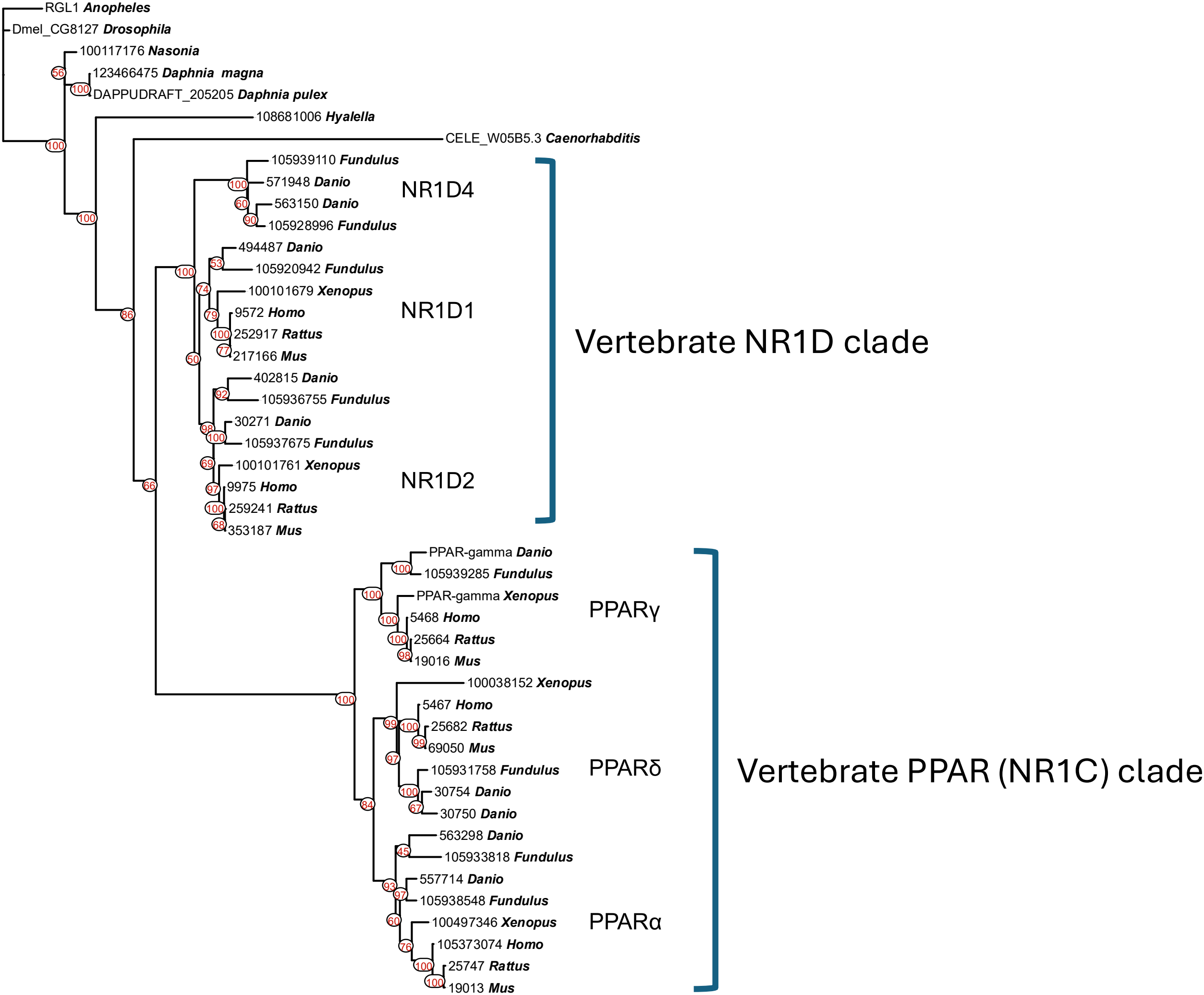
Phylogenetic tree of the PPAR ortholog gene family. The 13 taxonomic clade representatives are shown in Figure 5. The sum of the branch lengths between genes is proportional to their amino acid sequence divergence. Bootstrapping results are shown at each node of the phylogeny based on 100 resampling iterations.

### Concordance analysis of *Daphnia* and mouse hepatocyte differential gene expression of the RLM-PPARα pathway

Finally, we assessed the concordance of transcriptional responses between *Daphnia* and mouse, specifically among orthologs in the PPARα lipid metabolism pathway. We selected a subset of genes from our exposure dataset that represent the *Daphnia* and mouse orthologs of the human pathway that regulates lipid metabolism via PPARα (**Supplemental Table 9-10 B)**. We Z-normalised differential expression values for these genes to enable comparable visualisation of gene expression between species. Here, most of the 81 gene families in *Daphnia* consist of multiple-copy orthologs; however, 50 gene families contain one or more *Daphnia* orthologs that show a similar directional response to mouse (both species are either up- or down-regulated) upon exposure to WY-14,643. For 25 of the gene families, no *D. pulex* ortholog shares a directional response with mouse orthologs (**Figure 7**). For the 6 remaining gene families, we did not detect an expression signal in our data. When examining gene family concordance for which *Daphnia* orthologs and functional data are available, we find a shared directional response across *Daphnia* and mouse in both the PPAR and RXR gene families, as well as all gene families with specialised functions in peroxisomal lipid, mitochondrial and fatty acid metabolism, lipid transport and lipid storage, these include the ACOX1, HMGCS2, ACSL1, SLC27A2, CPT1A, CPT2, ACADM, CYP4A11, ME1, FADS1, ANGPTL4 and ABCB4 gene families. We also observe a concordant gene expression response in lipid metabolism-specific transcriptional regulator gene families for SREBF1, ESRRA, and NRH1H2. The ARNT, AHR, SULT and UGTA gene families, involved in xenobiotic metabolism, all contain at least one *Daphnia* ortholog with a shared directional response to their mouse orthologs, though AHRR does not. Moreover, we find that of the six PPARα:RXR co-activator complex (R-HSA-400206) gene families, five have concordantly expressed *Daphnia* and mouse orthologs. Of the five human PPARα co-repressor complex gene families, three have a *Daphnia* ortholog that shows a shared directional response with the mouse orthologs. Finally, for the remaining RLM-PPARα pathway genes, without specialised lipid and fatty acid metabolic roles, maintaining broader functions in transcriptional regulation or possessing pleiotropic functional programs, such as mediator complex genes, we find that 21 of 42 gene families possess a *Daphnia* and mouse ortholog with a shared direction of gene expression (**Figure 7**).

**Fig. 7.**
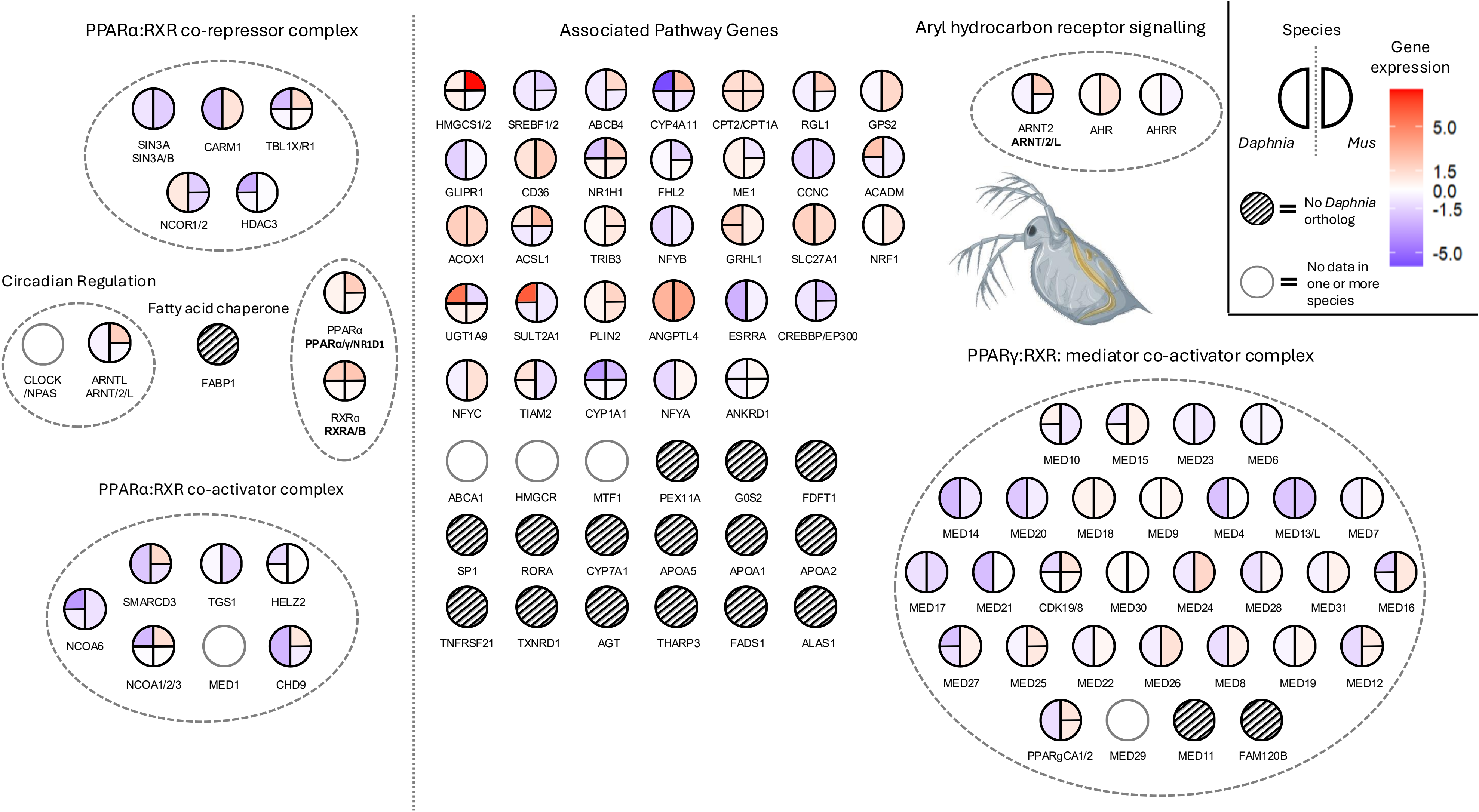
Concordance of *Daphnia* and mouse hepatocyte differential gene expression. Orthologous gene groups within the PPARα network regulating lipid metabolism are shown as circles. Each circle is split vertically; the left half shows *Daphnia* differential gene expression values (Log2 fold change), and the right half shows mouse hepatocyte values (Log2 fold change) after exposure to a high dose of pirinixic acid. When *Daphnia* and mouse1-1 orthologs are present within orthologous families, circles are split exactly in half. *Daphnia* and mouse many-to-many, one-to-many, and many-to-one orthologous groups display multiple expression values in each circle, with the top-left representing the *Daphnia* gene in that orthologous family with the highest absolute value and the top-right representing the mouse gene with the highest absolute value. The bottom quadrants show the genes within the orthologous families that have the most similar expression values across *Daphnia* (left) and mouse (right). Gene circles denote orthologous groups with no annotated orthologue in *Daphnia*. Black circles represent orthologous families for which no data were available. Functional data for species comparison were not obtained for genes absent from the *D. pulex* gene annotations (e.g., FABP1).

## Discussion

Model species are essential to biological research, aiding understanding of fundamental biological principles and human health and disease (*31*). A diverse group of metazoans often serves as stand-ins for humans, especially when direct testing on humans is unfeasible or unethical. This group includes mammals such as mice, other vertebrates such as zebrafish, and more distantly related invertebrates such as nematodes and arthropods. This approach is possible because all living organisms share common ancestors, and genetic material, as well as metabolic and developmental pathways, have been conserved throughout evolution. Yet, from an environmental toxicology perspective on human health, rodents are often the only taxonomic group used to identify and regulate harmful substances (*32*). Moreover, ethical and economic concerns exist about using rodents as the primary model for chemical safety testing (*1, 2*). This research highlights that invertebrate models warrant greater consideration for chemical safety testing because they share evolutionarily conserved molecular mechanisms despite lacking mammalian organ systems.

We chose the RLM-PPARα pathway for an extreme case study because its master regulator of fatty acid metabolism is primarily expressed in hepatocytes, and the transcription factor was named after the pronounced peroxisomal proliferation response observed in rodent livers (*33*). Although exogenous agonist activation of the receptor does not generally lead to hepatocellular carcinoma or high levels of peroxisome proliferation in humans, PPARs have significant health implications; dysregulation of this protein has been implicated in metabolic syndrome in humans, including diabetes, fatty liver disease, liver fibrosis and steatosis (*4, 5*). Toxicological research has suggested that PPARα can be activated and dysregulated by a range of environmentally toxic substances, including PFAS, phthalates, chlorinated by-products, metabolites of industrial solvents, agrochemicals, and high doses or off-target interactions of pharmaceuticals (*8, 34*). Concluding that this mammalian ligand-binding pathway is evolutionarily conserved between mouse and *Daphnia* in response to a shared substance requires strong evidence for conserved pathway components and response functions, under an equivalent receptor-level molecular mechanism.

### Shared functional response

This study provides evidence that transcriptional responses associated with PPAR-mediated lipid metabolism are evolutionarily conserved beyond vertebrates. Exposure to the PPARα agonist pirinixic acid (WY-14,643) produced substantially more differentially expressed genes in whole *Daphnia* than in primary mouse hepatocytes; nevertheless, both species showed enrichment of the dominant functional programmes (8 Reactome pathways) that are peroxisome-associated lipid metabolism and membrane phospholipid biosynthesis, altered by WY-14,643, accompanied by changes in the protein import machinery required to sustain or remodel peroxisomal function, plus xenobiotic metabolism and cellular stress responses. These expression-level similarities are consistent with the conservation of an ancestral metabolic response to lipid-active chemicals (*35*). Additionally, carboxylic acid metabolism pathways are enriched in both *Daphnia* and mouse hepatocytes, which is notable because WY-14,643 is a known synthetic functional mimetic of a carboxylic acid (*36*) and can elicit the same functional response as other fibrates or peroxisome proliferators through PPAR binding (*4*). However, the results do not establish that WY-14,643 activates a canonical *Daphnia* PPARα receptor, and the observed conservation may instead reflect regulation by an evolutionarily related or functionally equivalent nuclear receptor network.

The substantially larger number of responsive genes in *Daphnia* should not be interpreted as evidence that *Daphnia* is intrinsically more sensitive to WY-14,643. The two test systems differ in biological complexity and exposure context: whole *Daphnia* were analysed, whereas the mouse experiment used a single isolated cell type. The *Daphnia* transcriptome therefore captures the integrated response of multiple tissues, cell populations, and physiological systems, while the hepatocyte experiment is more restricted but mechanistically focused. Differences in effective exposure, compound uptake, metabolic transformation, receptor activation, and species sensitivity may also contribute to the disparity in the number of differentially expressed genes. Yet despite differences in the magnitude and composition of the species-specific responses, functional enrichment analysis revealed substantial convergence. At the higher exposure concentration, both *Daphnia* and mouse hepatocytes showed increased representation of fatty-acid and lipid metabolic processes, together with pathways associated with peroxisomal function and xenobiotic metabolism. These categories closely match established downstream consequences of PPARα activation in the vertebrate liver, including enhanced fatty-acid oxidation, peroxisomal activity, and chemical metabolism (*4–6*).

The strongest evidence for a shared PPAR-like transcriptional programme comes from gene set enrichment analyses of Hallmark-curated pathways, using one-to-one human orthologs of mouse and *Daphnia* genes exposed to WY-14,643. Gene sets that are strongly and significantly enriched in both species fall into expected functional categories, consistent with extensive knowledge of the rodent’s hyper-responsiveness to WY-14,643. For example, three Hallmark sets (the canonical core: fatty acid metabolism, peroxisome and oxidative phosphorylation) contain direct transcriptional targets of the PPAR/RXR heterodimer bound to PPREs in mammals that drive “classic” murine peroxisomal and mitochondrial β-oxidation (e.g., ACOX, ACSL, CPT1a). Upregulation of the Hallmark bile acid metabolism gene sets is diagnostic of an isotype-dependent PPAR response. Specifically, PPARα has previously been regarded as a mediator of bile acid glucuronidation (*37*), a metabolic reaction driven by UGT enzyme function (*38*), while positive enrichment of the xenobiotic metabolism and heme sets is consistent with the detection of a foreign lipophilic substance and a metabolic stress response (*39, 40*).

Convergence is also observed for specific Hallmark sets with negative normalised enrichment scores (NES), reflecting the 24-hour timeline of cellular adaptation. For example, we observe down-regulation of the MYC-targets V1 gene set in both models. This observation may indicate a metabolic signature associated with PPAR agonism. MYC is a well-known driver of cellular proliferation and tumorigenesis (*41*). Studies have indicated that PPARs inhibit tumour progression and suppress MYC activity, particularly in the case of PPARγ (*42, 43*). Typically, tumorigenesis is observed in mice upon exposure to a PPARα agonist. Our observation of negative enrichment for the MYC-targets gene set in mice may reflect the known transient nature of this transcription factor, an isotype-dependent response due to WY-14643’s ability to agonise both PPARγ and PPARα, or potentially a general cellular stress response (*36, 44*). PPARα agonists are also potent anti-inflammatory agents in the liver by binding to and repressing major pro-inflammatory transcription factors (e.g., NF-κB and AP-1), causing a steep drop in baseline inflammatory transcripts (*45*). Interestingly, we also observe a down-regulation of Reactome HIV viral replication pathways in our Reactome pathway analysis for both species. This may also be attributed to the known suppression of NF-kB and tumorigenesis transcripts (*46*). Taken together, these findings support known PPAR anti-inflammatory and anti-tumorigenic properties. Positive enrichments support known PPAR downstream on-target functionality.

The dose-response patterns were not uniformly monotonic. High-dose exposure produced larger average fold changes in both species and increased the number of down-regulated genes in Daphnia, consistent with a stronger perturbation of cellular homeostasis. However, at the lower concentration, more genes were significantly up-regulated in both datasets. This pattern may reflect threshold effects, transient or adaptive transcriptional responses, saturation of regulatory systems, or the recruitment of secondary stress and repression programmes at higher exposure that obscured or counteracted some primary responses. Because transcriptomes were measured at a single time point, it is not possible to distinguish among these possibilities. Time-course experiments and concentration-response modelling will be needed to determine whether the low-dose response represents an early adaptive phase and the high-dose response a later or more severe toxic state.

Altogether, the induction of these gene sets indicates that the cellular machinery required to respond to lipid-active chemicals is not restricted to vertebrate hepatocytes. Rather, the response may represent an ancient metabolic and detoxification programme that was subsequently incorporated into, and elaborated by, vertebrate PPAR signalling.

### Evolutionary origin of pathway components

The phylogenetic analysis offers an evolutionary explanation for the shared transcriptional response. Of the 99 orthologous groups representing the 119 human RLM–PPARα pathway genes, most (86) are inferred to have originated at or near the base of the animal lineage, whereas relatively few (11) were restricted to vertebrates or mammals. *Daphnia* retained all but five of these ancestral gene families, indicating that the majority of molecular components associated with vertebrate PPAR-regulated lipid metabolism were already present in the ancestral arthropod genome. These findings support an ancient origin for the underlying metabolic and biomolecular machinery. However, the receptor-level interpretation warrants greater caution.

The PPAR phylogeny places the arthropod E75 nuclear receptors – including the *Drosophila* E75 nuclear receptor (CG8127 or Eip75B) and the *D. pulex* gene DappuDraft 205205 – near the evolutionary branch that later gave rise to the vertebrate PPAR and NR1D lineages. This is consistent with the retention of an ancestral nuclear receptor function and with the evolutionary history of gene duplications restricted to the vertebrate lineage (*29*). However, this relationship does not demonstrate that Eip75B is a one-to-one functional counterpart of PPARα. Subsequent to this lineage-splitting event and before the origins of modern vertebrates, the phylogeny shows how a gene duplication led to functional diversification of two descendant vertebrate nuclear receptors, which now differ fundamentally in their transcriptional activity, primary physiological roles, and molecular partners (*4, 30, 47*); whereas PPARs act as transcriptional activators as a heterodimer with the Retinoid X Receptor (RXR), NR1Ds act exclusively as transcriptional repressors and work primarily as a monomer. After this initial gene duplication, but still before the origins of modern vertebrates, the phylogeny also traces the origins of the three PPAR isoforms (*29*) and the preservation of two NR1D isoforms within tetrapods, likely through two additional gene duplication events (mammals and other tetrapods entirely lost the NR1D4 lineage over evolutionary time).

The current consensus on nuclear receptor super-family evolution in terms of gene gain and loss over the animal phylogeny is that both the proto-PPAR and proto-NR1D lineages have existed in the common ancestor of arthropods, nematodes, and chordates (the urbilaterian) (*19, 48*). If correct, and if nematodes, arthropods and other moulting animals (the Ecdysozoa) are monophyletic (*19*), the absence of PPAR and NR1D among these animals is presumably because of their independent loss from their shared ancestral genome. By this account, the observed concordance between *Daphnia* and mouse hepatocyte differential expression of the RLM-PPARα pathway must be governed by different upstream transcription factors. The apparent absence of orthologs for a *Drosophila* PPARα:RXR co-activator complex (*19*) also argues against assuming that the vertebrate receptor mechanism is fully conserved. The *Daphnia* response may therefore be mediated by an ancestral receptor with overlapping functions, by Eip75B, E78 or another nuclear receptor, by HNF4-related regulation (*24*), or by a network-level response downstream of chemical-induced metabolic perturbation. As an example, chemical genetic studies have shown that *Drosophila* Eip75B directly responds to thiazolidinediones (such as Pioglitazone), synthetic agonists designed to activate human PPARγ (*23*). Moreover, both PPARγ and Eip75B (E78 also) are key regulators of lipid metabolism and adipogenesis in mammals and flies, respectively (*6, 21*).

Overall, concordance between species was strongest among genes with direct roles in peroxisomal lipid and fatty-acid metabolism, where all gene families with available functional information showed at least one or more ortholog in each species that shared a direction of gene expression in response to treatment. This pattern suggests that downstream metabolic functions may be more evolutionarily constrained than upstream regulatory components. Similar patterns have been well documented in other tightly regulated pathways, including sex determination in animal development, where the primary signals are remarkably plastic, yet the pathway universally converges on a DM-domain transcription factor family (*49*). In contrast, only 50% of gene families with broader regulatory or pleotropic functions showed concordant directionality, consistent with greater evolutionary divergence in transcriptional control. Such modular conservation is biologically plausible: core metabolic reactions and transport functions may be preserved because they perform similar cellular tasks, whereas receptor interactions, co-regulator recruitment, and promoter regulation can evolve more rapidly (*50*).

### Can *Daphnia* predict hepatotoxicity?

These findings support the potential use of invertebrates like *Daphnia* as a model for identifying conserved molecular and cellular responses associated with hepatotoxic chemicals, but they do not yet establish that *Daphnia* predicts hepatotoxicity in the strict organ-level sense. *Daphnia* lacks a vertebrate liver, and the present experiment did not measure a direct analogue of hepatic injury. Instead, it demonstrated convergence of transcriptional programmes that, in mammals, are associated with hepatic lipid metabolism and PPARα activation. The predictive value of invertebrates as alternatives to traditional mammalian test species will therefore depend on whether these conserved responses correlate with independently measured adverse outcomes in vertebrate systems, and whether they can distinguish adaptive metabolic activation from pathological toxicity.

Several limitations constrain the interpretation of these findings. Most importantly, the comparison involved whole *Daphnia* and isolated mouse hepatocytes, so differences in tissue composition, cellular context, chemical uptake, and effective exposure prevent direct comparison of transcriptome size or fold-change magnitude. The study also examined a single compound, two concentrations, and one time point, and therefore cannot distinguish primary receptor-mediated responses from secondary stress or compensatory responses (*51*). Functional inference was further dependent on orthology assignments to human pathway annotations, which may preferentially capture conserved genes while overlooking lineage-specific regulatory components. Finally, the evolutionary absence of genes should be interpreted cautiously because incomplete genome annotation can mimic gene loss. Validation using independent exposure experiments, tissue- or cell-specific measurements, and physiological toxicity endpoints will be necessary. We are currently conducting single-cell transcriptomics investigations of the same treatments in whole *Daphnia* and *Drosophila* to determine whether we can identify tissue and cell types functionally like the liver. Comparative physiology indicates that insects’ fat body is comparable to vertebrate adipose tissue and liver, with oenocytes functioning like hepatocytes by mobilising lipids and processing hydrocarbons and excess carbohydrates(*22*). In contrast, crustaceans like *Daphnia* possess a multifunctional organ called the hepatopancreas, which produces digestive enzymes, absorbs nutrients, stores fat and glycogen, filters haemolymph, detoxifies harmful substances, and processes heavy metals (*22, 52, 53*).

Overall, our findings indicate that the molecular foundations of PPAR-associated lipid and xenobiotic responses are substantially older than vertebrate PPAR receptors and the vertebrate liver. *Daphnia* and mouse hepatocytes responded to WY-14,643 with convergent enrichment of fatty-acid, lipid, peroxisomal, xenobiotic, and stress-related programmes, while comparative genomics showed that most genes in the mammalian RLM–PPARα network have deep evolutionary origins in animals. The data therefore support the use of invertebrates as models for investigating conserved metabolic responses to PPAR-active chemicals. However, they do not yet demonstrate a canonical PPARα mechanism or establish direct prediction of mammalian liver injury. Future studies should identify the *Daphnia* and *Drosophila* cell types affected, determine which nuclear receptors mediate the response, and link the conserved transcriptional signatures to validated adverse outcomes across a broader range of chemicals and taxa.

## Methods

### Toxicological exposures for gene expression monitoring

We utilised *D. pulex* isolate TCO (*54*) to compare the transcriptomes of pre-adult females exposed to two concentrations of WY-14,643 solubilised in 5% DMSO against the control condition (5% DMSO only). The pre-experimental animals were reared in nanopure water reconstituted to moderate hardness at 20°C under a 16:8 light-dark cycle at a density of approximately one individual per five mL. The animals were fed *Scenedesmus* algae daily (75,000 cells/mL). We cultured neonates (< 24 hours old) from one generation prior to WY-14,643 exposure to control for maternal effects. Synchronised *Daphnia,* based on maturity time, were divided into 12 groups of 20 animals in 150 mL beakers. Each group served as a biological replicate and was exposed to WY-14,643 at 100 μM (low), 300 μM (high), or 0 μM (control) and then starved 48 hours. We then harvested the animals into 1.5 mL Eppendorf tubes and froze them in liquid nitrogen.

In a separate experiment, we treated primary cultured hepatocytes from B6C3F1 mice exposed to 100 µM or 300 µM Wy-14,643 alongside untreated controls (0.1% DMSO) for 48 hours. Primary hepatocytes were isolated from 8-week-old male B6C3F1 mice (Envigo, Indianapolis, USA) using a 2-step collagenase perfusion as previously described (*55, 56*). We determined hepatocyte viability by trypan blue exclusion, which confirmed viability greater than 90%. Hepatocytes were plated at a density of 1×106 cells per 60 mm culture dish in DMEM-F12 culture medium. The cell culture medium was replaced after 4 hours to remove nonviable cells. Following overnight incubation, the cell culture medium was replaced with treatment (100 or 300 µM Wy-14,643) and control medium (0.1% DMSO), respectively.

Gene expression data were acquired by competitive hybridisation of cDNA on 60 oligonucleotide microarrays (*54, 57*), directly contrasting RNA abundance across four biological replicates under the two treatment conditions against the same control conditions. The *Daphnia* array was designed to investigate 22,076 genes represented by three unique probes, 13,232 genes represented by two unique probes, and 357 genes represented by a single probe; the remaining probes were derived from transcriptionally active regions that are not annotated to genes and were excluded from this comparative toxicology study. The mouse array was designed to explore 44,170 genes, each represented by three probes.

Total RNA from whole *Daphnia* and mouse hepatocytes was isolated using Trizol (Invitrogen) and RNeasy columns (Qiagen), which included a DNase treatment. The quality of the total RNA preparations was assessed using the Bioanalyzer 2100 system (Agilent). Four biological replicates were compared. Two Wy-14,643-treated replicates were labelled with Cy-3 (green) dye, two control replicates were labelled with Cy-5 (red) dye, and the third and fourth replicates involved a dye flip.

Starting with at least 0.5 μg of total RNA, we performed a single round of RNA amplification using the MessageAmpTM II aRNA kit (Ambion), yielding more than 100 μg of RNA for both tissue types. With 10 μg of cRNA, we synthesised double-stranded cDNA using the Invitrogen SuperScript Double-Stranded cDNA Synthesis kit, employing a random hexamer primer and DNA labelling with a 1 O.D. Cy-labelled random nonamer primer (either Cy3- or Cy5-coupled) and 100U Klenow fragment (3’>5 exo) per 1 μg of double-stranded cDNA. We performed dual-colour hybridisation (15 µg of both Cy-labelled samples), post-hybridisation washing, and scanning in accordance with CGB Technical Report 2010-01 (*58*). Images were obtained using an Axon GenePix 4200A scanner with GenePix 6.0 software. We extracted data from each experiment using NimbleScan v2.4 software (Roche NimbleGen, Inc., Madison, WI) and imported them into an in-house analysis pipeline using Bioconductor (*59, 60*) for quantile normalisation across chips, subarrays, samples, and replicates.

We evaluated differential expression using LIMMA and EBarrays (*61, 62*), based on the median signal of probes representing genes in *Daphnia*; for mouse, we retained the probe with the highest absolute expression per gene. The significance of expression differences was assessed using the Benjamini-Hochberg method to calculate the False Discovery Rate (*63*).

### Comparative Functional Analysis

To compare gene expression data for similarity between *Daphnia* and mouse upon exposure to high- and low-dose WY-14,643, we conducted a functional investigation of responsive gene sets using statistical enrichment analysis of Gene Ontology biological processes with Panther (GObp) (*64, 65*) for both high- and low-dose experiments. This analysis was repeated to detect the enrichment of GObp and Reactome pathways (*11, 66*) by mapping both species’ genes to their human orthologs using gene family information from OrthoDB v10.3 (*67*). Where necessary, gene identifiers were converted for both species using UniProt, BioDBnet, and gProfiler to obtain the highest incidence of mapped orthologous genes (*68–70*). To avoid confusion and potential bias in the statistical results due to copy-number variation in genes between the two species, we restricted our investigation to single-copy gene orthologs. We defined single-copy orthologs based on OrthoDB v10.3 orthology assignments; gene families with only *Daphnia* and a single *Homo sapiens* gene were categorised as single-copy orthologs and used for further functional analyses. Additionally, we interrogated the Molecular Signatures Database (MSigDB) (*71*) for statistically enriched Hallmark gene sets among the highest- and lowest-ranked differentially expressed genes in *Daphnia* and mouse. Hallmark gene sets are a curated collection of 50 high-confidence gene sets in the MSigDB designed for Gene Set Enrichment Analysis (GSEA) (*72*). They summarise specific, well-defined biological states or processes, including proliferation/cancer signalling, immune response, metabolism, development/differentiation, and hormone/stress signalling. Again, we used single-copy human ortholog IDs as input for our gene set enrichment analyses.

### Comparative analysis of the PPAR-pathway

To interpret the gene expression data in light of the known modes of action of the PPARα agonist, we examined the evolutionary conservation of the ‘Regulation of Lipid Metabolism by PPARα’ (RLM-PPARα) pathway. This pathway is curated within the Reactome database (R-HSA-400206) (*11*) and comprises 119 protein-coding genes in the human genome which belong to 99 distinct ortholog groups. Our phylogenetic analyses of the evolutionary conservation of genes within this pathway included homologs identified within the reference genomes of six vertebrate and seven invertebrate species. The species were selected to represent the same diverse array of animal clades as in our previous work (*3*), including *Homo sapiens*, *Mus musculus*, *Rattus norvegicus*, *Xenopus tropicalis*, *Danio rerio*, *Fundulus heteroclitus*, *Daphnia magna*, *Daphnia pulex*, *Drosophila melanogaster*, *Hyalella azteca*, *Nasonia vitripennis*, *Anopheles gambiae*, and *Caenorhabditis elegans*. The amino acid sequences for genes shared among these species were retrieved from OrthoDB version 12.1 (*73*). The evolutionary origins of RLM-PPARα pathway genes were inferred among ancestral species (the internal nodes of the animal phylogeny) based on their presence or absence in the 13 extant species, using Dollo parsimony (*28*) and the Count software package (*74*).

### Multiple sequence alignment

Protein sequences for the PPAR gene family were aligned using the local alignment tool T-Coffee (version 11.0) (*75*). TrimAL was subsequently utilised to remove poorly aligned regions of amino acid residues using the parameter *automated1*, thereby preserving only the most strongly conserved regions of the aligned proteins (*76*).

### Phylogenetic inference

The WAG amino acid substitution model was selected to determine amino acid sequence similarity for the tree topology (*77*). The WAG substitution algorithm integrates both maximum parsimony and maximum-likelihood estimation for phylogenetic inference. The phylogenetic tree topology was generated using PHYML for maximum likelihood and non-parametric bootstrapping, with node inference based on 100 replicates (*78*). Alignment curation, phylogenetic inference, and non-parametric bootstrapping were conducted using Phylemon2 (*79*). The phylogenetic tree was created using iTOL (*80*).

## Acknowledgement

This project received funding from the European Union’s Horizon 2020 Research and Innovation programme under Grant Agreement No. 965406 (PrecisionTox). This output reflects only the author’s view, and the European Union cannot be held responsible for any use of the information contained herein. Special thanks to Jacqueline Lopez for producing the transcriptome data.

## Author contributions

Conceptualization: JKC, JRS, JK

Methodology: SG, LMK, BAH, SG

Investigation: SG, JRS, JKC

Visualization: SD, JKC

Supervision: JKC, JRS Writing—original draft: SG

Writing—review & editing: JKC, JRS, LMK, JEK

## Supplemental Materials

**Supplemental Table 1 A** – Mouse hepatocytes genome-wide differential expression data comparing Treatment (T) versus Control at High dose (H) and Low dose (L) exposures. Results include Log2 Fold Changes (M) for each microarray probe annotated to genes, the average Log2 expression across the two conditions (A), the t-statistic (t), the statistical significance level (pvalue) and the FDR-corrected significance level (qvalue). Three contrasts are provided: High dose Treatment versus High dose Control (HT-HC), Low dose Treatment versus Low dose Control (LT-LC) and High dose Treatment versus Low dose Treatment (HT-LT). The probes used for Differential Expression (DE) analysis are indicated as “1” in the second column.

**Supplemental Table 1 B** – *Daphnia* genome-wide differential expression data comparing Treatment (T) versus Control at High dose (H) and Low dose (L) exposures. Results include Log2 Fold Changes (M) for each annotated gene represented as the average of probes mapped to the gene, the average Log2 expression across the two conditions (A), the t-statistic (t), the statistical significance level (pvalue) and the FDR-corrected significance level (qvalue). Three contrasts are provided: High dose Treatment versus High dose Control (HT-HC), Low dose Treatment versus Low dose Control (LT-LC) and High dose Treatment versus Low dose Treatment (HT-LT).

**Supplemental Table 2 A** – Raw output table from PANTHER statistical enrichment analysis querying Gene Ontology biological processes for *Daphnia* exposed to high-dose WY-14,643, treatment vs control. This analysis used PANTHER gene annotations for *Daphnia*.

**Supplemental Table 2 B** – Raw output table from PANTHER statistical enrichment analysis querying Gene Ontology biological processes for Mouse exposed to high-dose WY-14,643, treatment vs control. This analysis used PANTHER gene annotations for mouse.

**Supplemental Table 3 A** – Raw output table from PANTHER statistical enrichment analysis querying Gene Ontology biological processes for *Daphnia* exposed to high-dose WY-14,643, treatment vs control. Before running the analysis, *Daphnia* gene IDs were converted to human gene IDs following one-to-one ortholog mapping.

**Supplemental Table 3 B** -Raw output table from PANTHER statistical enrichment analysis querying Gene Ontology biological processes for Mouse exposed to high dose WY-14,643, treatment vs control. Before running the analysis, mouse gene IDs were converted to human gene IDs following one-to-one ortholog mapping.

**Supplemental Table 4 A** – Raw output table from PANTHER statistical enrichment analysis querying Reactome Pathways for *Daphnia* exposed to high-dose WY-14,643, treatment vs control. Before running the analysis, *Daphnia* gene IDs were converted to human gene IDs following one-to-one ortholog mapping.

**Supplemental Table 4 B** -Raw output table from PANTHER statistical enrichment analysis querying Reactome Pathways biological for mouse exposed to high dose WY-14,643, treatment vs control. Before running the analysis, mouse gene IDs were converted to human gene IDs following one-to-one ortholog mapping.

**Supplemental Table 5 A** – Raw output table from PANTHER statistical enrichment analysis querying Gene Ontology biological processes for *Daphnia* exposed to low-dose WY-14,643, treatment vs control. This analysis used PANTHER gene annotations for *Daphnia*.

**Supplemental Table 5 B** – Raw output table from PANTHER statistical enrichment analysis querying Gene Ontology biological processes for Mouse exposed to low-dose WY-14,643, treatment vs control. This analysis used PANTHER gene annotations for mouse.

**Supplemental Table 6 A** – Raw output table from PANTHER statistical enrichment analysis querying Gene Ontology biological processes for *Daphnia* exposed to low-dose WY-14,643, treatment vs control. Before running the analysis, *Daphnia* gene IDs were converted to human gene IDs following one-to-one ortholog mapping.

**Supplemental Table 6 B** – Raw output table from PANTHER statistical enrichment analysis querying Gene Ontology biological processes for Mouse exposed to low-dose WY-14,643, treatment vs control. Before running the analysis, mouse gene IDs were converted to human gene IDs following one-to-one ortholog mapping.

**Supplemental Table 7 A** – Raw output table from PANTHER statistical enrichment analysis querying Reactome Pathways for *Daphnia* exposed to low dose WY-14,643, treatment vs control. Before running the analysis, *Daphnia* gene IDs were converted to human gene IDs following one-to-one ortholog mapping.

**Supplemental Table 7 B** – Raw output table from PANTHER statistical enrichment analysis querying Reactome Pathways biological for mouse exposed to low dose WY-14,643, treatment vs control. Before running the analysis, mouse gene IDs were converted to human gene IDs following one-to-one ortholog mapping.

**Supplemental Table 8** – Ortholog matrix denoting the 99 gene families of the human RLM-PPAR pathway and how many orthologs belong to each of the 13 representative species as inferred by OrthoDB V12.

**Supplemental Table 9** – Table listing mouse and *Daphnia* orthologs (Gene IDs) for each of the 99 gene families of the human RLM-PPAR pathway as inferred through OrthoDB v12.

**Supplemental Table 10 A** – *Daphnia* orthologs of the human RLM-PPAR pathway and their corresponding WY-14,643 treatment vs control exposure data (Log 2-fold change, p value, FDR).

**Supplemental Table 10 B** – Mouse orthologs of the human RLM-PPAR pathway and their corresponding WY-14,643 treatment vs control exposure data (Log 2-fold change, p value, FDR).

